# Annotrieve: unified access to eukaryotic genome annotations facilitates biodiversity genomics

**DOI:** 10.64898/2026.12.22.776184

**Authors:** Emilio Righi, Fabio Zanarello, Roderic Guigó

## Abstract

Availability of eukaryotic genomes is growing at an unprecedented scale. However, the capacity to learn the underlying biology depends on genome annotations: maps of the precise location of genes and transcripts. Today, genome annotations are produced through different unconnected pipelines. They are indexed and distributed by repositories that differ in file layout, naming conventions and search interfaces. As a consequence, assembling a comparable set of annotations for a species or a clade remains a manual, error-prone and time-consuming task. We present Annotrieve, a platform that centralises discovery, comparison and retrieval of eukaryotic genome annotations without duplicating the underlying resources. A weekly pipeline harvests GFF3 annotations from Ensembl, NCBI RefSeq, NCBI GenBank and the Community Registry, resolves each annotation to an INSDC assembly accession and an NCBI Taxonomy identifier, and extracts a uniform set of feature summaries and gene-, transcript- and BUSCO-level statistics. Thanks to Annotrieve, we assessed the amount and distribution of eukaryotic annotations, quantified their quality, revealed pipeline-associated differences and identified uneven representation of non-coding genes. As of December 2026, the platform collects 19,436 annotations for 9,210 species across 15,720 assemblies. Data are exposed through an API that serves a web application and a command-line interface. Annotrieve is open source under the MIT licence and available at https://genome.crg.cat/annotrieve.

## Introduction

Biodiversity genomics initiatives are generating reference genome assemblies at a rate that was unimaginable a decade ago. The Earth BioGenome Project (EBP; Lewin et al., 2022) coordinates this effort globally, and the initiatives affiliated with it organise it along two complementary axes. Some are defined geographically, such as the Darwin Tree of Life (DToL; Darwin Tree of Life Project Consortium, 2022) in Britain and Ireland, the European Reference Genome Atlas (ERGA; Mazzoni et al., 2023) across Europe, or the Catalan Initiative for the EBP (CBP; Corominas et al., 2024) at regional scale; others are defined taxonomically, such as Project Psyche, which targets the ∼11,000 species of Lepidoptera occurring in Europe (Wright et al., 2025), and PLANeT, which targets the whole of the land plant tree of life (Wang et al., 2026). Together these efforts aim to sequence the genomes of all named eukaryotic species. An assembly, however, only becomes biologically interpretable once it is annotated with the localisation of genes and transcripts. As a consequence, the number of publicly available eukaryotic genome annotations is also growing. Reflecting, however, the complexities of genome annotation (Guigó, 2023; Brown et al., 2024; Freedman and Sackton, 2025), structural annotation has become a rate-limiting step between sequence production and biological insight, and only a fraction of the available assemblies are annotated (Saenko et al., 2026a). Conversely, for species of particular interest, multiple assemblies may exist and more than one annotation may be available for each of them.

Traditionally, a large fraction of these annotations is distributed by a small number of large repositories that operate independently of one another. NCBI RefSeq releases curated annotations produced by the Eukaryotic Genome Annotation Pipeline (EGAP; O’Leary et al., 2016; Goldfarb et al., 2025); GenBank distributes annotations submitted by the assembly submitters themselves (Clark et al., 2016); Ensembl publishes both its curated annotations (Genebuild) and its rapid-release annotations for newly assembled genomes (Aken et al., 2016). In addition, individual consortia and laboratories release further annotations on project web sites, in institutional repositories or alongside publications. Each of these sources has its own directory layout, file naming scheme, release cadence, metadata model and search interface, and only some of them expose a programmatic query interface (O’Leary et al., 2024).

Three properties of this landscape make annotations hard to use at scale. The first is discoverability: no index spans the repositories, and each holds its own notion of what identifies an organism and an assembly, so establishing which annotations exist for a species or a clade means querying every source in turn and reconciling their identifiers manually. The second is comparability: when several annotations describe the same assembly, no provider publishes a standardised summary of content (e.g., gene counts) that can be set against another’s, so the differences between annotations become apparent only after each has been downloaded and parsed locally. The third is semantic heterogeneity: feature types, transcript types, biotypes and attributes are applied inconsistently across sources and across species.

Several resources address parts of this problem. Genomes on a Tree (GoaT) collates genome-relevant metadata and sequencing status across the eukaryotic tree of life (Challis et al., 2023); NCBI Datasets provides a uniform command-line and API entry point to NCBI-hosted assemblies and their annotations (O’Leary et al., 2024); the BioGenome Portal supports project-level management of biodiversity genomics data, including user-supplied annotations (Righi and Guigó, 2025). Format-level tools such as AGAT, gffread and gffutils normalise and query individual GFF3 files (Dainat et al., 2026; Pertea and Pertea, 2020; Dale). Quality-assessment tools such as BUSCO estimate the completeness of an annotated gene set from the fraction of near-universal single-copy orthologues it recovers (Manni et al., 2021; Tegenfeldt et al., 2025), and have become the standard for reporting annotation completeness. However, scores are computed independently and are rarely available, or comparable, across the annotations of a species or a clade. What is missing is a layer that operates across providers at the level of the annotation itself: one that resolves every annotation into a common metadata schema linked to an assembly and a taxonomy, describes its content and completeness in comparable terms before any file is processed, and makes both the metadata and the underlying files programmatically accessible. Such a layer is, in practice, what the FAIR principles (Wilkinson et al., 2016) require of annotation data: annotations become findable through a common index, accessible through a documented interface, interoperable through a single file format, and reusable because their provenance is preserved and each is linked to a unique identifier.

Here we present Annotrieve, a platform designed to fill that gap. Annotrieve scrapes eukaryotic GFF3 annotations weekly from Ensembl, NCBI RefSeq and NCBI GenBank, and from the Community Registry, through which groups can index annotations already published elsewhere. It links each GFF3 to an International Nucleotide Sequence Database Collaboration (INSDC; Gonzalez-Porta et al., 2026) assembly accession and to an NCBI Taxonomy identifier (Schoch et al., 2020) and its lineage, and computes the related statistics under a unified FAIR metadata schema, thus allowing comparison of GFF3 files from different sources. Annotrieve was built around four design principles: 1) Attribution: the GFF3 source files are left untouched and always remain attributed to the related provider; 2) Comparability: every annotation passes through the same extraction pipeline, so the metadata and statistics derived from it follow one common schema and can be compared directly across sources and providers; 3) Taxonomy-aware: all the statistics are rolled up to their taxonomic lineage, thus allowing for clade-wide queries; 4) Automation: the whole data integration flow is automated, with almost no manual curation. The same API serves a web application and a command-line interface (CLI) client (annocli), so the resource can be used equally for interactive exploration and for reproducible bulk retrieval. In Results we present the content of the resource, the interfaces through which it can be accessed and integrated into bioinformatics applications, and three analyses made possible by Annotrieve. In Materials and methods we describe the data integration pipeline and its architecture. Finally, the Discussion returns to the broader implications and advantages of a unified access point to eukaryotic genome annotations in the era of biodiversity genomics.

## Results

### Content of Annotrieve

Public genome resources are growing faster than they are annotated. Since 2016, the cumulative number of eukaryotic species with an assembly in NCBI GenBank has grown faster than the number of those with an annotation (Figure 1). The fraction of species with at least one annotation rose to a peak of 42.8% in 2016 and has since fallen to 31.3%. Of the 29,450 eukaryotic assembled species, 9,210 have at least one annotated assembly.

**Figure 1.**
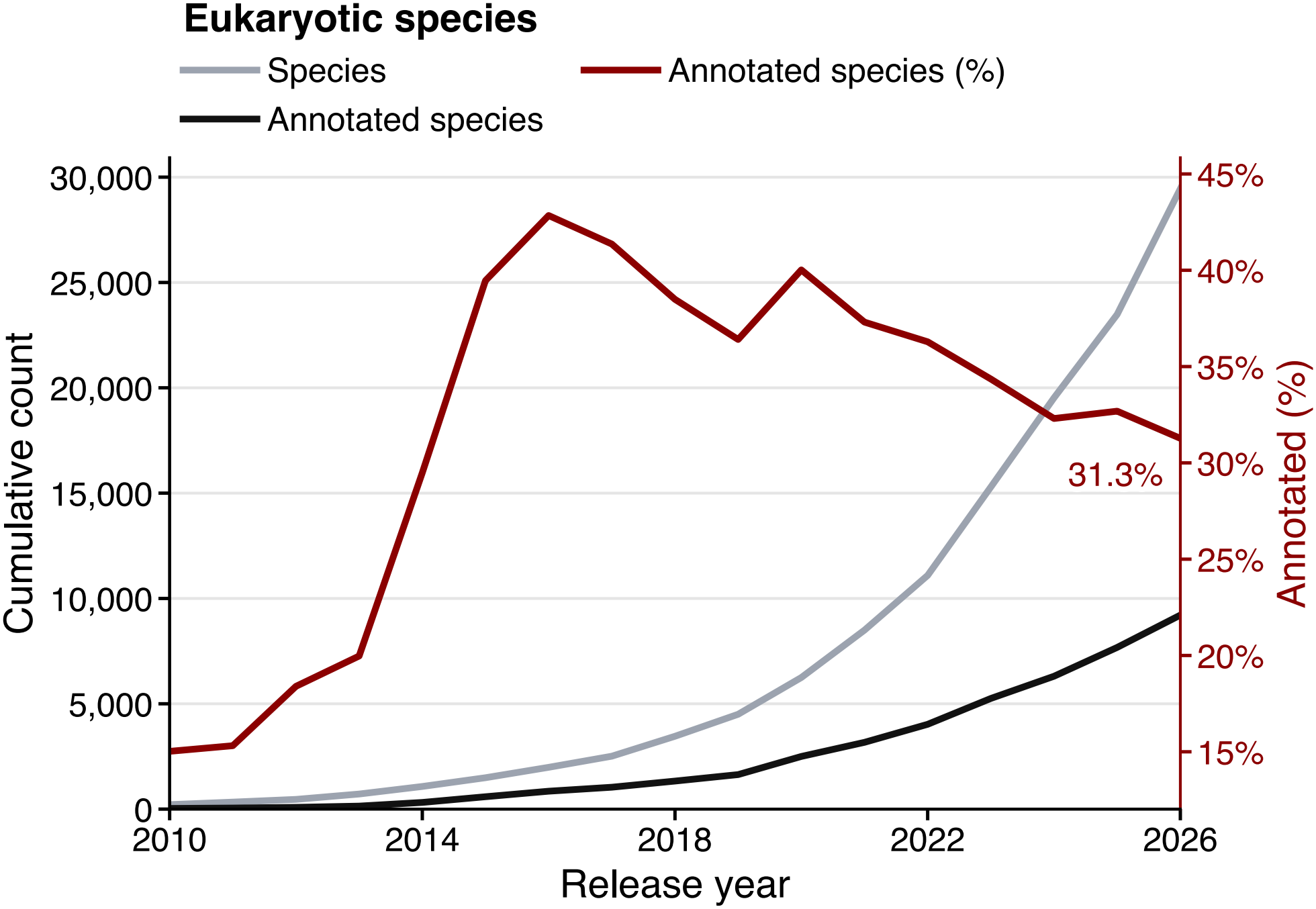
Annotation coverage of sequenced eukaryotic species. Cumulative number of eukaryotic species with at least one assembly in NCBI GenBank (grey), and of those with at least one annotation in Annotrieve (black), by release year (left axis). The red line gives the percentage of species that are annotated (right axis). Species are as assigned using NCBI Taxonomy, with subspecies, strains and cultivars counted under their species. Data as of December 2026: 9,210 of 29,450 species (31.3%) are annotated.

As of December 2026, Annotrieve indexed 19,436 annotations. These annotations are sourced from four places: NCBI GenBank, which holds annotations submitted by the community together with their assemblies; NCBI RefSeq, which provides curated, high-quality annotations; Ensembl, which provides rapid-release and curated annotations; and the Community Registry, which collects annotations from third-party pipelines and labs, submitted via GitHub (TOGA2 annotations, projected by homology from a reference gene set, are the first example; Malovichko et al., 2026). Together they cover 15,720 distinct assemblies and 9,210 species across Eukaryota (Table 1). The rate of annotation released to the public is rapid and just between 2022 and 2026 the number of available annotations in the main public repositories more than doubled (Figure 2A).

**Table 1.**
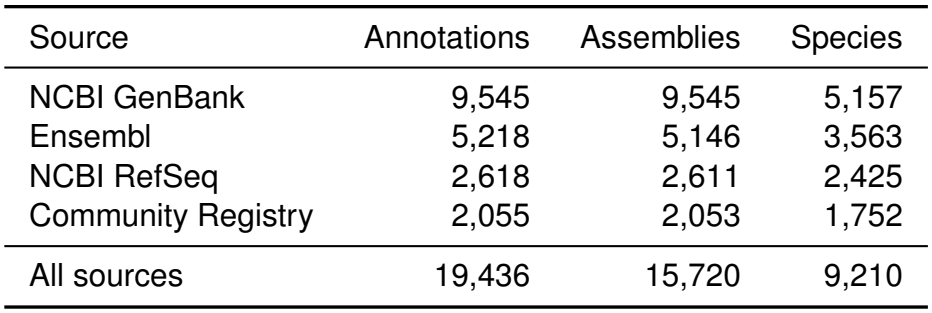
Annotations, assemblies and species in Annotrieve by source, as of December 2026. The GenBank (GCA_) and RefSeq (GCF_) copies of an assembly, as paired by NCBI, are counted once and different versions of an assembly are counted separately. Species are as assigned by NCBI to each assembly, with subspecies, strains and cultivars counted under their species. An assembly or species annotated by more than one source counts once in each of those sources’ rows, and once in the All sources row.

**Figure 2.**
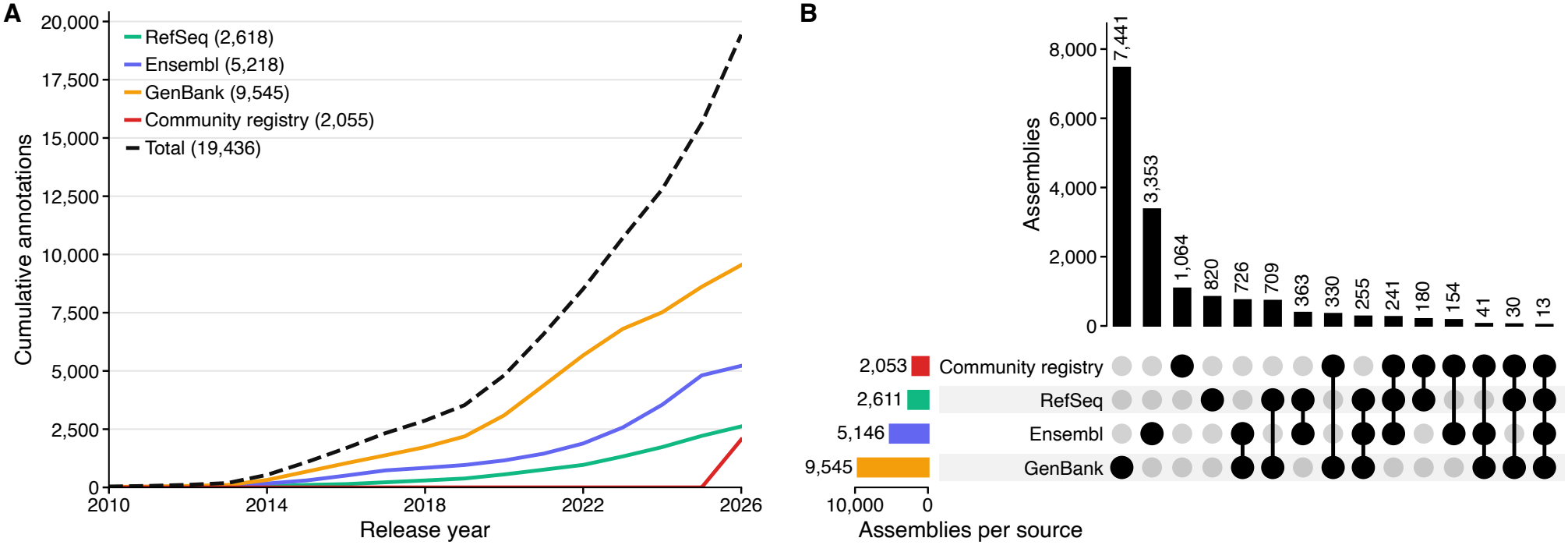
Annotation sources and their overlap as of December 2026. **(A)** Cumulative number of annotations from each source by release year of the annotation. The dashed line gives the total across sources. Each source’s total number of annotations is given in parentheses. **(B)** UpSet plot of the assemblies annotated by each source. Vertical bars give the number of assemblies annotated by exactly the combination of sources marked below. Horizontal bars give the total number of assemblies annotated by each source. Assemblies are counted as in Table 1.

Annotrieve reflects the complexity of genome annotation resources: a species can have several assemblies, and an assembly can have several annotations. When the GenBank and RefSeq accessions of an assembly are counted as one, 3,042 of the 15,720 annotated assemblies (19.4%) are annotated by more than one source, and 13 are annotated by all four sources (Figure 2B). An assembly can also carry several annotations from the same source. For example, the human GRCh38.p14 and mouse GRCm39 references carry five and six annotations, respectively. Annotations of the same assembly also differ in their content and how they name objects. For example, the Ensembl, TOGA2 and GenBank annotations of the pig (*Sus scrofa*) assembly T2T_pig1.0 contain 19,133, 26,955 and 21,707 coding genes, respectively, while only the Ensembl annotation contains non-coding genes (22,207; Supplementary Table S1). Annotations of different species also differ in what they contain and how they name it. Across three *Drosophila* annotations (Supplementary Table S1), one has long non-coding RNAs (lncRNAs) typed as lncRNA, the second has lncRNAs typed as lnc_RNA and the third one contains only mRNAs. Redundancy and heterogeneity together mean that choosing an annotation requires comparing its content and quality before employing it in downstream analysis. Annotrieve provides that comparison from a single index across the whole of Eukaryota.

### Accessing the Annotrieve resource

Annotrieve is designed around a public API that exposes the metadata and statistics of every annotation, assembly and species in the resource (documented at genome.crg.cat/annotrieve/api-docs). Users can query the API directly or through two clients built on it. A command-line interface (CLI; github.com/guigolab/annocli) provides programmatic access, and together with the API it supports integration into pipelines and automated workflows (see Programmatic access in Materials and methods). A web application (genome.crg.cat/annotrieve), implemented in Next.js, supports interactive exploration and is organised into five sections: *Search and filtering, Comparison, Visualisation, Taxonomy summary*, and *Upload and download* (Figure 3), described below.

**Figure 3.**
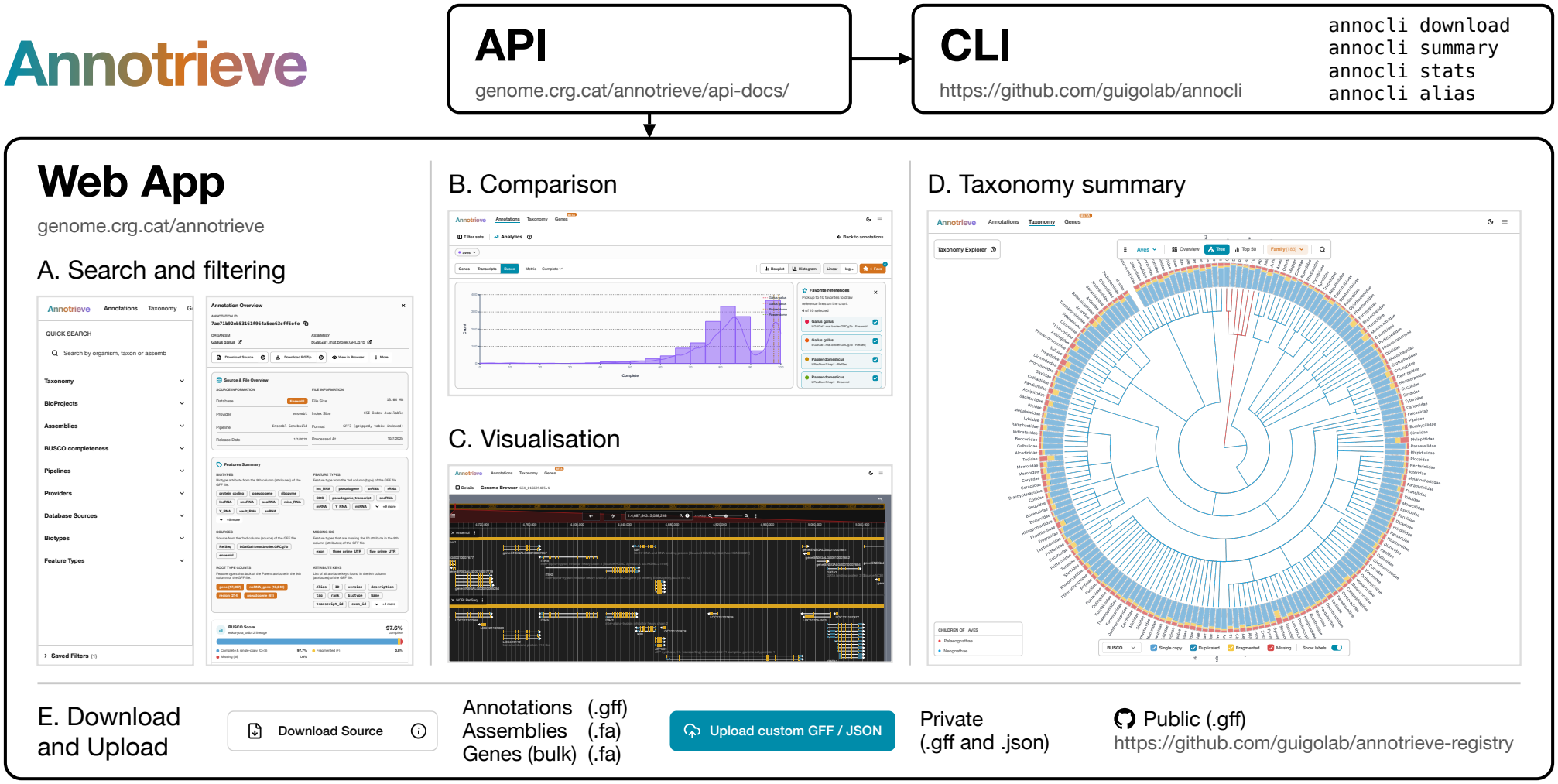
Access points to Annotrieve. The public API (top) serves both the single-page application (Web App, bottom) and the annocli command-line client (CLI, top right), whose four commands are listed. The web application panels are views of the live site. **(A)** Search and filtering: the filter sidebar of the annotations page, and the Annotation Overview of the Ensembl annotation of the chicken (*Gallus gallus*) assembly GRCg7b, with its source and file information, feature summary, BUSCO score and the start of its gene and transcript statistics. **(B)** Comparison: histogram of BUSCO completeness across all Aves annotations, with four selected annotations drawn as reference lines: the Ensembl and RefSeq annotations of chicken and of house sparrow (*Passer domesticus*). **(C)** Visualisation: the embedded JBrowse 2 genome browser of the chicken assembly GRCg7b, with the Ensembl and RefSeq annotations on parallel tracks. **(D)** Taxonomy summary: radial tree showing mean BUSCO scores of 183 Aves families. **(E)** Download and upload: annotations (GFF3), assemblies (FASTA) and bulk gene sequences (FASTA) can be retrieved directly from the interface. A custom GFF3 or JSON can be uploaded into the comparison view, where it is kept private. The Community Registry allows users to index their annotations on Annotrieve.

#### Search and filtering

A single search box accepts a species scientific name, an NCBI Taxonomy identifier, a clade scientific name, an assembly name or its INSDC accession. If the species searched for is not indexed, the closest taxon in the tree is suggested, so the user can continue from its clade. Results can then be narrowed by source database, annotation provider, pipeline, assembly level, RefSeq category (whether the assembly is reference), release date, presence of specific feature types (third column of the GFF3) or biotypes and BUSCO completeness. Because filters are encoded in the URL, a filtered view is a shareable link that can be cited, and the same filter set can be applied against the API. When a single annotation is selected, the user can browse its details in a dedicated panel that contains information about the corresponding assembly, the features and biotypes present in the annotation, the BUSCO score, and the summary statistics for genes and transcripts annotated in the annotation (Figure 3A). The BUSCO score and the summary statistics are computed uniformly for every annotation in order to facilitate the comparison across annotations. Annotations can also be searched by the genes they contain. On the Genes page, users type one or more gene symbols or prefixes, optionally restricted to a set of clades, and the page returns every annotation whose GFF3 file contains that symbol or alias. Each gene links to its original record, and any selection can be viewed in the browser or downloaded as sequences (see *Visualisation* and *Upload and download* below).

#### Comparison

Annotations can be grouped by filter sets (for example all Mammalia, or Aves annotations from RefSeq only) and the groups’ statistics can be compared side by side. The comparison uses pre-computed statistics (see Feature summary and statistics). For each group it reports gene counts by category, transcript counts by type, length distributions and BUSCO completeness, and any single metric can be drawn as a boxplot or histogram across the members of each group (Figure 3B). This suits two kinds of questions: how clades differ (Mammalia versus Aves), and how annotation pipelines differ on the same clade (Aves annotated by RefSeq versus Ensembl). Single annotations can be saved as favourites. Favourites are drawn as reference lines over the group plots (Figure 3B) and can also be opened in a dedicated view for detailed comparison. That view shows the feature types and biotypes annotations share, the transcript-type composition, and a heatmap of any statistic by transcript type. Users can also add their own annotations to this view (see *Upload and download* below).

#### Visualisation

Annotations can be inspected in an embedded JBrowse 2 genome browser (Diesh et al., 2023) (Figure 3C). Each annotated gene model shows its exons, introns, UTRs and direction of transcription. When multiple annotations for an assembly are available, they can be browsed on parallel tracks, allowing inspection of differences and similarities between annotation methods. Moreover, by clicking on a feature of interest, the genome browser returns the details encoded in the GFF3 file, and offers the possibility to download the sequence of the feature of interest in FASTA format.

#### Taxonomy summary

A navigable taxonomy view shows, for any clade, the number of organisms, assemblies and annotations it contains, together with summary values of gene count, transcript count and BUSCO metrics. Summary values for a given taxon (e.g. Mammalia) are computed as the mean of the gene and transcript counts and BUSCO completeness values of all the annotations that belong to the taxon (median, standard deviation, min and max can be obtained with an API call). Because these aggregates are pre-computed, a phylum opens as quickly as a species. The view is offered as a radial tree with one bar per tip (Figure 3D), so a user can see at once how large each clade is and how a metric such as BUSCO completeness varies across it.

#### Upload and download

Every indexed annotation can be downloaded from the web application in GFF3 format, together with the FASTA sequence of its assembly (Figure 3E). Genes selected on the Genes page (see *Search and filtering*) can be downloaded in bulk as FASTA (CDS, transcript, protein or genomic region). Sequences are extracted from the GFF3 models with gffread (Pertea and Pertea, 2020) over nucleotide sequences fetched from NCBI. Users can also upload a private GFF3 file into the comparison view and compare it with public annotations without it being added to the index. This may be useful for lab-generated annotations, which can be compared with annotations already produced for the same species, or for species of the same clade, by the large annotation providers. Comparison of metrics can give some indication of the reliability of an annotation, although pipeline biases should also be taken into consideration (Figure 5). Annotations can instead be shared permanently with the community through the Community Registry. A contributor can submit their annotations using a GitHub pull request, specifying a stable URL together with the accession of the NCBI assembly the annotation refers to. The weekly pipeline then treats the file like any provider annotation, computing the same statistics and BUSCO completeness scores and indexing it under the same taxonomy. Inclusion requires no change to how a lab publishes its files, only that they are web-hosted, in GFF3 and linked to an NCBI assembly accession. Detailed instructions on how to submit annotations are given on the registry GitHub page (github.com/guigolab/annotrieve-registry) and in Community Registry.

### BUSCO scores annotation quality across the entire eukaryotic collection

The quality of most genomics analyses depends on the quality of the underlying gene models, so users of an annotation want to know how complete it is before they work on it. BUSCO (Manni et al., 2021) is a widely used approach to measure the completeness of protein-coding gene annotations. It counts the single-copy orthologues expected in a lineage that the annotated proteins recover. Annotrieve computes the BUSCO score of protein-coding gene annotations, as part of the processing pipeline (see Annotation completeness) and stores the result with the other statistics. We score all annotations against the eukaryota BUSCO lineage (eukaryota_odb12) made of 129 genes expected to be present in all eukaryotic genomes. We preferred this approach to the clade-specific lineages, for three reasons: it is cheap enough to run on every annotation in a weekly automated pipeline, it gives values that are directly comparable across the whole of Eukaryota, and it tracks the clade-specific score. Of the 19,015 annotations with a BUSCO score (98% of all annotations), most are highly complete (Figure 4A) and the median annotation recovers 95.3% of eukaryotic BUSCO genes. However, 2,790 annotations (14.7%) fall below 80%.

**Figure 4.**
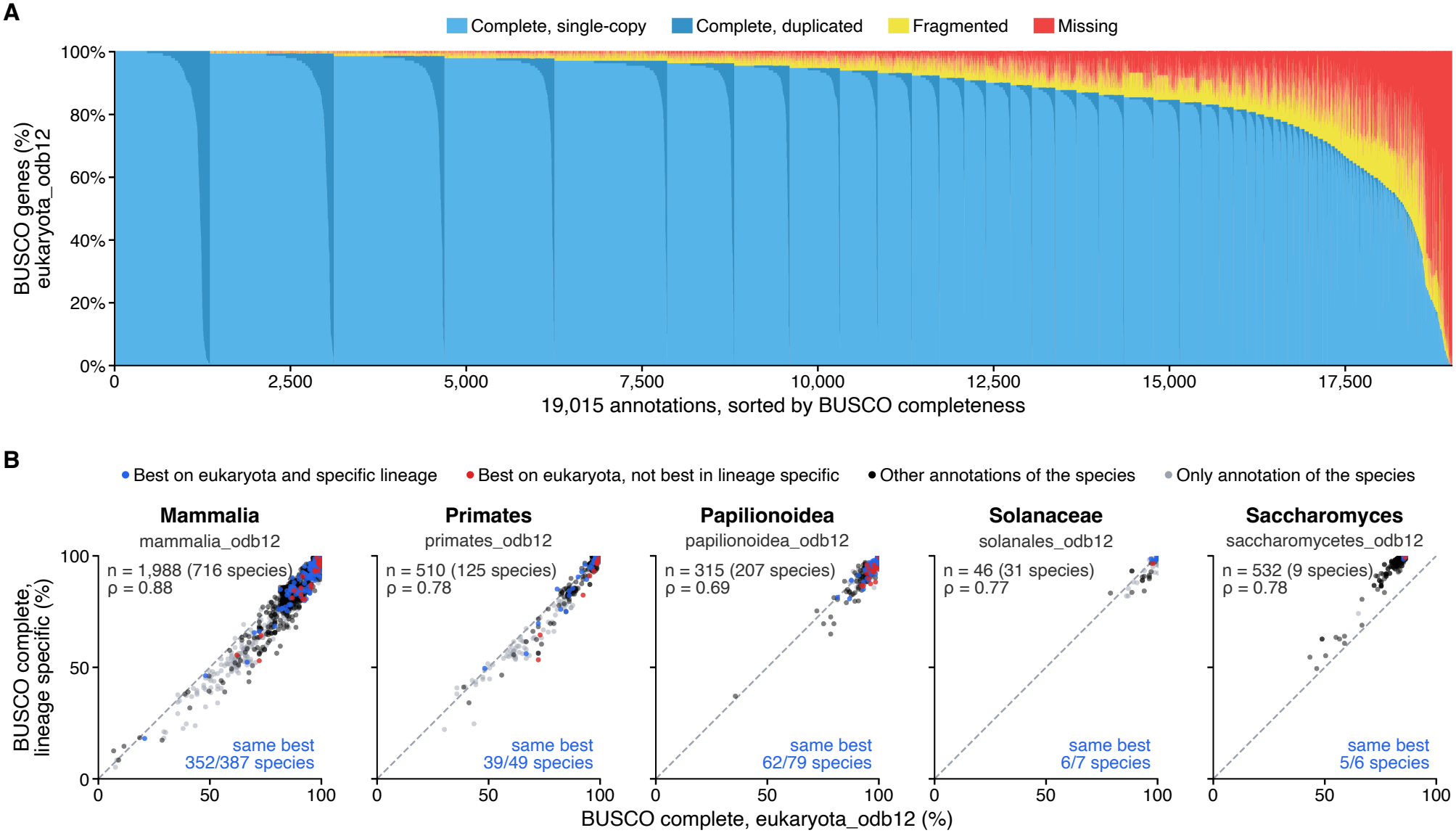
BUSCO completeness of the annotations in Annotrieve. **(A)** BUSCO completeness of 19,015 annotations with the 129 eukaryota_odb12 markers. Each column is one annotation and shows the percentage of markers that are complete and single-copy, complete and duplicated, fragmented or missing. Annotations are sorted by decreasing completeness. **(B)** BUSCO completeness with eukaryota_odb12 (x axis) against completeness with the closest lineage-specific set (y axis, lineage name is the scatterplot’s title) for every annotation in five taxonomic groups. Each panel gives the number of annotations and of species, and Spearman’s *ρ*. The dashed line marks y = x. Grey points are the only annotation of their species. For each species with several annotations, the annotation with the highest eukaryota_odb12 completeness is blue if it is also the best of its species with the lineage-specific set, and red otherwise; the other annotations of the species are black. The bottom-right corner of each panel gives the number of species with several annotations whose best annotation is the same with both sets. Species follow the NCBI Taxonomy, with subspecies, strains and cultivars counted under their species. Data as of December 2026.

**Figure 5.**
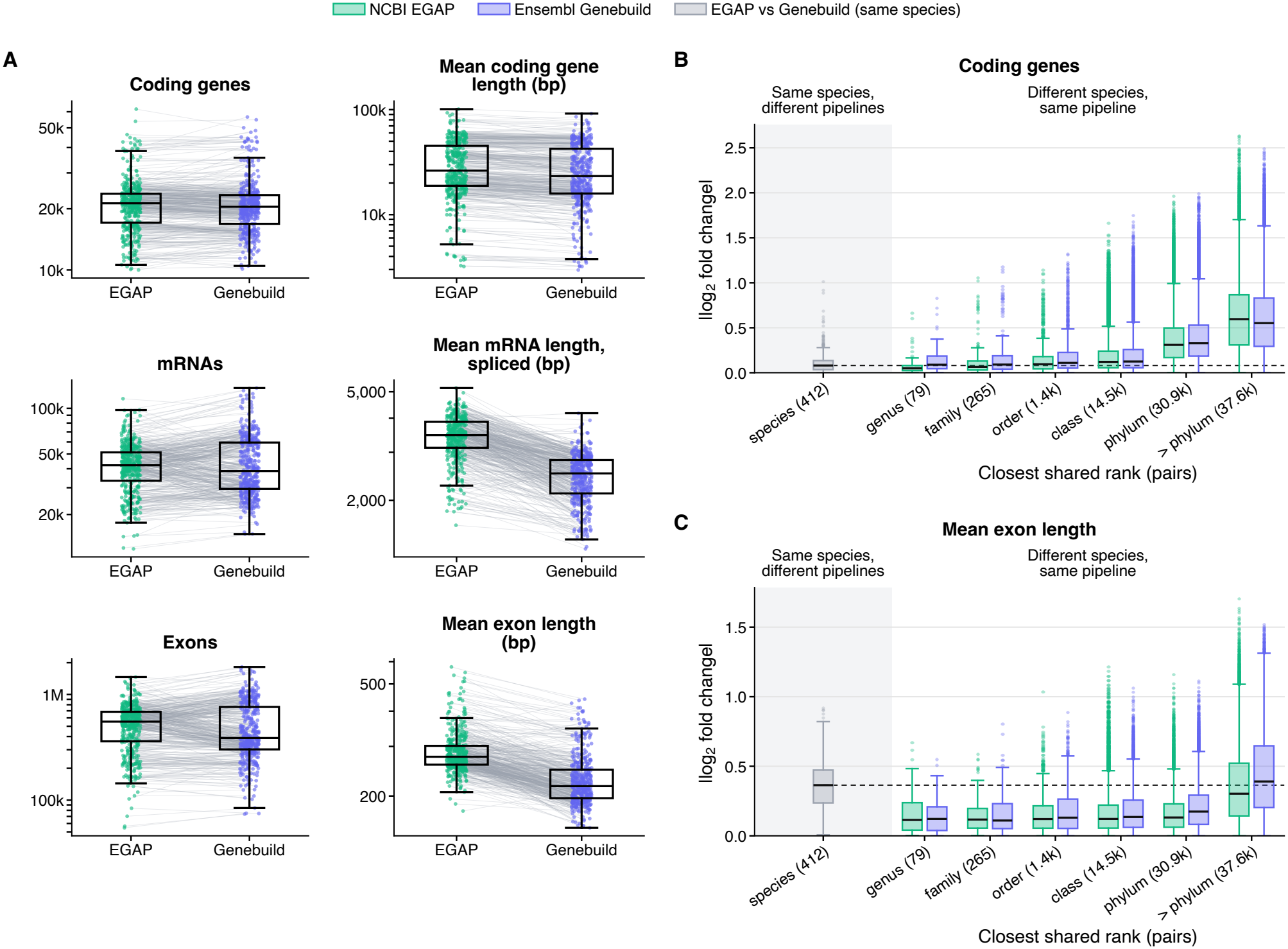
Differences between annotation pipelines compared with differences between species. The NCBI EGAP (RefSeq) and Ensembl Genebuild annotations of the same reference assemblies were compared (412 species). When a pipeline annotated an assembly more than once, its latest annotation was used. **(A)** Counts (left) and mean lengths (right) of coding genes, mRNAs and exons in the two pipelines, on a log scale. Each point is one species, and a grey line joins its two annotations. **(B, C)** Absolute log_2_ fold change in **(B)** coding gene count and **(C)** mean exon length. The first box (species) gives the difference between the two pipelines on the same assembly. The other boxes give the differences between pairs of species, grouped by the closest taxonomic rank they share (number of pairs in parentheses) annotated by the same pipeline. Data as of December 2026.

We also asked whether the eukaryotic score, computed on 129 conserved genes, is a good proxy for the score obtained with the much larger clade-specific sets. We ran BUSCO again on the annotations of five taxonomic groups using the BUSCO gene set defined by the closest lineage, which ranges from 2,319 genes in saccharomycetes to 12,277 genes in mammalia (Figure 4B, Supplementary Table S2). In the mammalian, Papilionoidea and Solanaceae annotations the two scores are strongly rank-correlated while in primates only 35% of the annotations score higher with the eukaryotic set. When we investigated further, we found the results to be dominated by *Homo sapiens*, which contributes 289 of the 510 annotations, and the eukaryotic set scores higher in only 3.5% of these annotations. When *Homo sapiens* is excluded, the eukaryotic score is higher for 76% of primate annotations and the ranking correlation rises to 0.97, in line with the other lineages. For species with more than one annotation, we then asked whether ranking annotations by eukaryotic BUSCO completeness selects the same best annotation as ranking them with the lineage-specific BUSCO set. Among mammalian species the annotation with the highest eukaryotic score is also the best, or tied for best, in 352 of 387 species (91%). In the other groups it is the same in 39 of 49 (80%), 62 of 79 (78%) and 6 of 7 (86%) species for Primates, Papilionoidea and Solanaceae, respectively. In general, when the two sets disagree, the annotation preferred by the lineage-specific set is only slightly better. *Saccharomyces* behave differently, as the eukaryotic set underestimates completeness in all 532 annotations, by a median of 14.4 percentage points, and no annotation goes above 86% (111 of 129 genes). This ceiling comes, at least in part, from eukaryotic BUSCO genes that are lost in this clade or too divergent for the eukaryote-wide profiles to recognise (8 are missing from every annotation; Supplementary Table S3), and does not mean the annotations are incomplete. However, the ranking correlation still holds (*ρ* = 0.78; the best annotation is the same in 5 of 6 species). The eukaryotic score is therefore reliable for ranking annotations within a clade, but its absolute value can differ from the clade-specific one. For clades with extensive lineage-specific gene loss, it should be read as a lower bound on completeness.

### Annotation pipeline discrepancy exceeds species differences at the summary statistics level

Differences in structural annotation propagate to downstream comparative analyses such as orthology inference (Prieto-Baños et al., 2025), so comparisons across species are generally safer when all annotations come from the same pipeline. The size of Annotrieve and its pre-computed statistics let us measure on a systematic basis how strongly the choice of pipeline, rather than the biology of the species, shapes annotated feature counts and lengths. We selected the reference assemblies of 412 species annotated by both NCBI EGAP (O’Leary et al., 2016; Goldfarb et al., 2025) and Ensembl Genebuild (Aken et al., 2016) (the two official annotation pipelines of RefSeq and Ensembl, respectively) and computed, for each, the absolute log_2_ fold change between the two annotations in six metrics of protein-coding genes: count and length of gene bodies, mRNA transcripts and exons (for a detailed description of the metrics see Feature summary and statistics in Materials and methods). We then computed the same differences between every pair of species annotated by the same pipeline, grouped by the closest taxonomic rank the two species share, and asked whether two annotations of the same assembly by different pipelines differ more or less than annotations of different species by the same pipeline. If the metrics mainly reflected biology, two pipelines annotating the same genome should agree more closely than one pipeline annotating two different species. For metrics describing element length (e.g. exon length) this was not the case, revealing substantial pipeline differences.

Figure 5A shows the values of the six metrics in the two pipelines. Lengths differed in a consistent direction. NCBI EGAP reports longer exons, mRNAs and genes in 94%, 96% and 84% of species, respectively. In terms of count, NCBI EGAP gave more mRNAs in only 43% of species and more exons in 56%, yet the two pipelines differed by a median of 1.36 fold in mRNA count and 1.38 fold in exon count. Figure 5B and C compare the pipeline gap with the differences between species annotated by the same pipeline. Coding gene count behaves as expected, as counts from the two pipelines on the same assembly differed by a median of 1.06 fold, and species of the same order, or more distant, differed by more than that in both pipelines (Figure 5B). Mean exon length instead differed by 1.29 fold between pipelines, which is more than between species at any distance in NCBI EGAP, and more than between species of the same phylum in Ensembl Genebuild (Figure 5C). Across the six metrics (Supplementary Figure S1), the median difference between species exceeded the pipeline gap in both pipelines from the order onwards for coding gene count and mean coding gene length, and only between phyla for mRNA count and exon count, and for mean spliced mRNA length it was never exceeded. Thus, for four of the six metrics, two annotations of the same genome by different pipelines differed more than two species of the same class annotated by the same pipeline. Pooling annotations across pipelines can therefore confound biological comparisons, and Annotrieve’s source filters and group comparison make it straightforward to stratify by pipeline. The pipeline gap was computed between NCBI EGAP and Ensembl Genebuild only, and may differ for other pipelines.

### Annotrieve reveals incomplete and inconsistent annotation of non-coding RNA genes across the eukaryotic tree of life

Pipelines also differ in which gene classes they annotate. We compared protein-coding genes with three classes of non-coding genes, lncRNA (Figure 6), ribosomal RNA (rRNA; Supplementary Figure S2) and transfer RNA (tRNA; Supplementary Figure S3), in ten major eukaryotic lineages (gene categories are defined in Feature summary and statistics). Almost all annotations (98%) contained mRNAs. By contrast, the proportion with lncRNAs ranged from 87% in molluscs to 3% in Ascomycota, and was half or less in mammals (50%), flowering plants (40%) and birds (27%) (Figure 6A). rRNAs and tRNAs were also often missing and overall, 39% of annotations had none of the three classes. As every eukaryote needs rRNAs and tRNAs for translation, their absence reflects how the annotations were produced, not the biology of the species. Where non-coding genes were annotated, their number varied far more than that of protein-coding genes. We measured this as the geometric standard deviation across annotations of the same lineage. In annotations with lncRNAs, protein-coding gene counts typically varied by 1.1 to 1.5 fold, compared with 3.3 to 6.9 fold for lncRNA genes in nine lineages and 23.2 fold in Basidiomycota (Figure 6B). In Ascomycota, half of the annotations with lncRNAs had no more than two lncRNA genes. This variation is not only due to differences between pipelines, as in Ensembl Genebuild annotations of mammals, birds, fishes and insects, lncRNA gene counts varied by 5.7 to 8.6 fold, and protein-coding gene counts by less than 1.3 fold. A similar trend was observed in rRNA (3.2 to 8.5 fold; Supplementary Figure S2B) and tRNA (1.9 to 10.7 fold; Supplementary Figure S3B). Finally, we observed that the provenance (source database) of lncRNA annotations also differed between lineages (Figure 6C). In vertebrates, the largest share of annotations with lncRNAs belonged to species with lncRNAs from both RefSeq and Ensembl. Species with lncRNAs from Ensembl but not RefSeq accounted for most of these annotations in insects (69%), molluscs (64%) and cnidarians (54%), for about half in flowering plants (47%), and for nearly all in fungi (97%). rRNA and tRNA provenance is reported in Supplementary Figures S2C and S3C. Thus, unlike protein-coding genes, non-coding genes are incompletely and inconsistently represented across annotations, even for classes as conserved as rRNAs and tRNAs. Neither the absence of a non-coding class from an annotation nor a difference in gene counts between annotations can be taken as a biological signal without considering how the annotations were produced.

**Figure 6.**
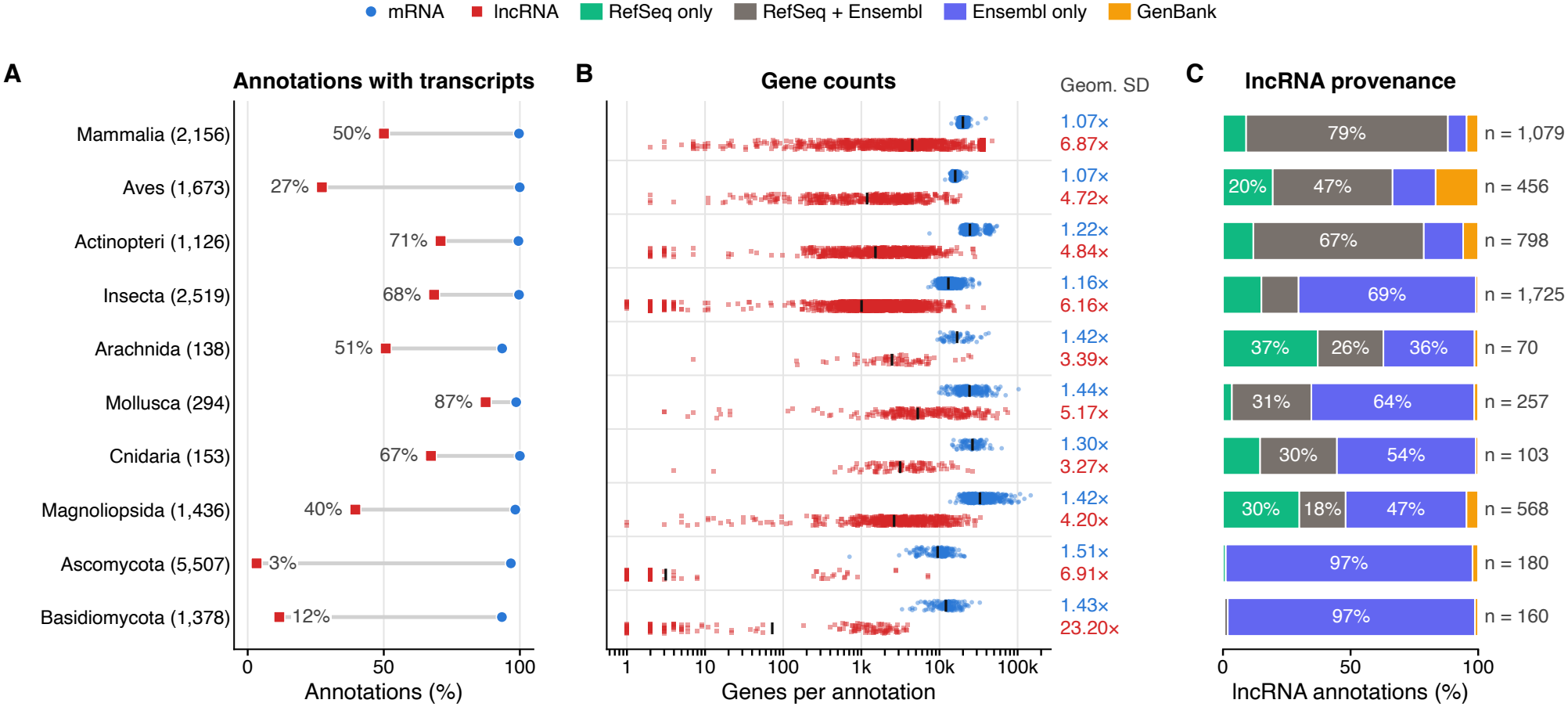
mRNA and lncRNA annotation across ten eukaryotic lineages. All annotations in each lineage are included, and the number of annotations is given in parentheses. An annotation is counted as having mRNAs or lncRNAs if it contains at least one transcript of that type (lncRNAs typed lnc_RNA or lncRNA). **(A)** Percentage of annotations with mRNA (blue circles) and lncRNA (red squares) transcripts. The value next to each square gives the percentage with lncRNAs. **(B)** Number of protein-coding genes with mRNAs (blue) and of non-coding genes with lncRNAs (red) in each annotation that has lncRNA transcripts, on a log scale. Black ticks mark the geometric mean. The values on the right give the geometric standard deviation across annotations (2 to the power of the standard deviation of log_2_ counts, a value of 1*×* means identical counts in all annotations; 5*×* means that counts typically lie between one-fifth and five times the geometric mean of the lineage). **(C)** Source of the annotations with lncRNA transcripts (number of annotations on the right). RefSeq + Ensembl marks annotations that contain lncRNAs from both RefSeq and Ensembl. Data as of December 2026.

## Materials and methods

### Data sources and annotation tracking

Annotrieve currently ingests annotations from four sources: NCBI RefSeq, NCBI GenBank, Ensembl and the Annotrieve Community Registry, a public repository through which groups can register annotations they host themselves (Figure 7). Discovery of candidate files is delegated to a separate repository, Genome Annotation Tracker (github.com/guigolab/genome-annotation-tracker), which scans each provider via a scheduled job and emits a tab-separated-values (TSV) file per source (refseq_annotations.tsv, genbank_annotations.tsv, ensembl_annotations.tsv, community_annotations.tsv). Each row records the access URL, the source database, the assembly accession, the NCBI Taxonomy identifier, the organism name, the release date, the file last-modified timestamp and the MD5 checksum published by the provider. Separating discovery from ingestion keeps provider-specific logic outside the platform. The import job reads the source TSVs and discards every row whose source URL and source MD5 already match a record in the database, so only new or modified files enter the pipeline.

**Figure 7.**
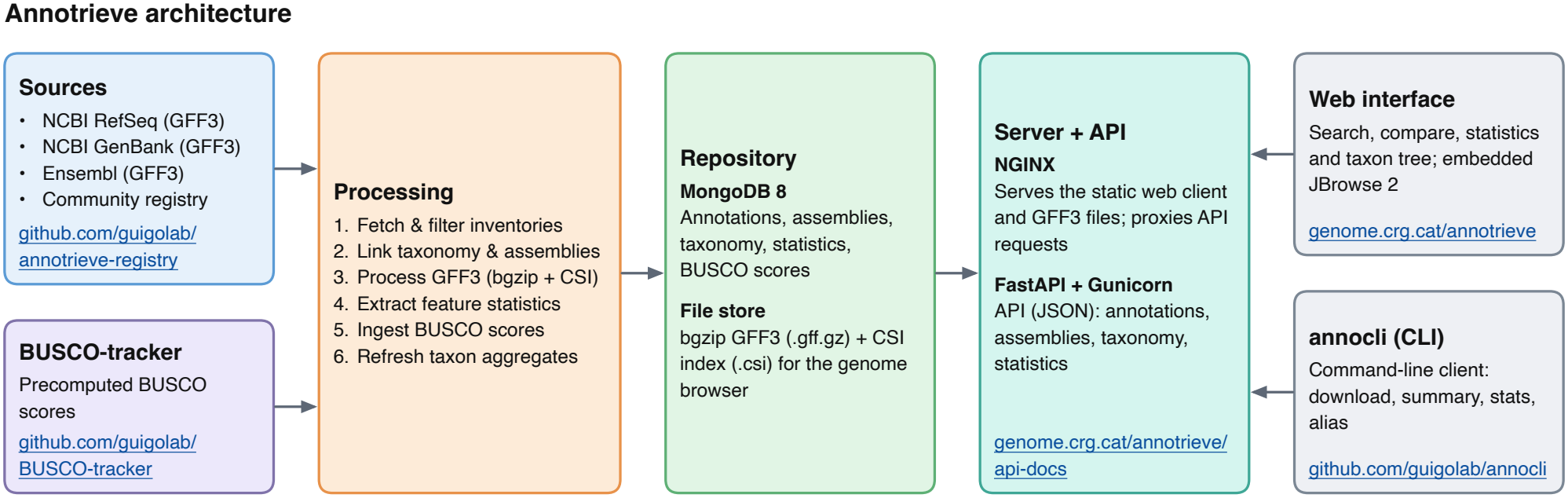
Data flow from the provider repositories to the three access interfaces (API, Web, CLI).

### Community Registry

Annotations lacking a deposition route into Ensembl, RefSeq, or GenBank are integrated through the Annotrieve Community Registry, a public GitHub repository in which each project is a folder containing two files: a *manifest*.*yaml* (provider, pipeline method and version, plus optional description, license, contact, and homepage; validated against a JSON schema) and a two-column *annotations*.*tsv* mapping NCBI assembly accessions (GCA_/GCF_) to HTTPS URLs of GFF3 files, plain or gzipped. With this approach, only the URL addresses are stored and annotation files remain at the provider. Contributions are submitted as pull requests and checked by a containerised validation workflow, which confirms that each new accession exists in NCBI (NCBI Datasets CLI (O’Leary et al., 2024)), that each URL is reachable and serves valid GFF3 containing ID and Parent attributes, and that the file can be sorted and indexed with bgzip/tabix as in the Annotrieve pipeline. Accepted entries are added by the Genome Annotation Tracker into a community annotation table, which is imported into Annotrieve during the weekly update. The first entry to the registry was the Hiller Lab (Senckenberg Research Institute), which registered 2,055 TOGA2 comparative annotations spanning mammals, birds, percomorph fishes, and testudines, each linked to its NCBI assembly accession.

### Annotation processing and identity

Each candidate file is retrieved over HTTP. The file is then streamed through a normalisation pipeline that moves the header lines to the beginning of the file, while the data lines are sorted by sequence identifier and start and end coordinates. The MD5 checksum of the resulting uncompressed stream is computed, and the stream is written in BGZF format with its CSI index file computed with tabix v1.19 (Li, 2011). The MD5 of the sorted, uncompressed content is used as the annotation identifier. This choice has two useful consequences. Identical content published at two different URLs, or republished at a new path by the same provider, resolves to a single record whose source metadata is reconciled rather than duplicated. Conversely, a file that changes at the same URL yields a new identifier, so releases can be distinguished. Records that fail at any stage are written to an error collection together with the failure message, and the corresponding files are removed. The collection is then exposed through the API for manual review. Apart from sorting, the content of the original file is never modified. Once a month, the source URL of every annotation is queried for existence, and annotations whose file is no longer available are removed from the database. The related data such as assemblies, organisms, taxonomy and BioProjects left without any annotation are also removed. The locally stored BGZF copy is used for range queries to serve intervals (byte slices) to the embedded genome browser.

### Assemblies, taxonomy and sequence identifiers

Every annotation is linked to an assembly and to an organism. Assembly metadata (accession, name, level, status, RefSeq category, submitter, BioProjects, assembly statistics and the paired GenBank/RefSeq accession) is retrieved through NCBI Datasets (O’Leary et al., 2024), and annotations whose assembly cannot be resolved are not ingested. Taxonomic lineages are resolved via NCBI Taxonomy, and stored as an ordered list from the organism to the root. The lineage array is indexed on annotations, assemblies and organisms, so a query at any rank is a single indexed lookup rather than a tree traversal, resulting in faster responses. Sequence-identifier reconciliation is handled through two complementary records, the annotation and the assembly. For each annotation, the set of sequence identifiers present in the file is extracted from the CSI index and stored. For each assembly, the NCBI assembly report is parsed and stored (GenBank accession, RefSeq accession, UCSC-style name, submitter name and chromosome name). Matching these two sets yields, for any annotation-assembly pair, a mapping between the identifiers used in the GFF3 and those used in the FASTA. This information is exposed through the API and used by the alias command of the CLI.

### Feature summary and statistics

During ingestion, a feature summary and summary statistics are extracted from each GFF3 file, applying the same metadata schema to all files. The feature summary is derived from the second (source), third (feature type) and ninth (attributes) columns. It records the distinct feature types (e.g. gene, mRNA, exon, CDS), the attribute keys and biotype values present, the counts of root-level features (features without a parent, e.g. genes), and whether the file contains biotype attributes, CDS features, and exon features. For the summary statistics, gene-transcript-exon hierarchies were reconstructed from the ID and Parent attributes. Each gene is assigned to one of three categories: pseudogene, if its feature type has pseudogene; coding, if it has CDS children or a protein_coding biotype; or non-coding, if it has exon children but did not meet either of the previous criteria (e.g. lncRNA, miRNA, tRNA). Genes without exon children are not counted. For each gene category, the gene count, length distribution, and counts per biotype and transcript type are stored (Table 2). Transcripts are summarised by transcript type, including counts, length and spliced-length distributions, exon and CDS statistics, and the category of the parent genes.

**Table 2.**
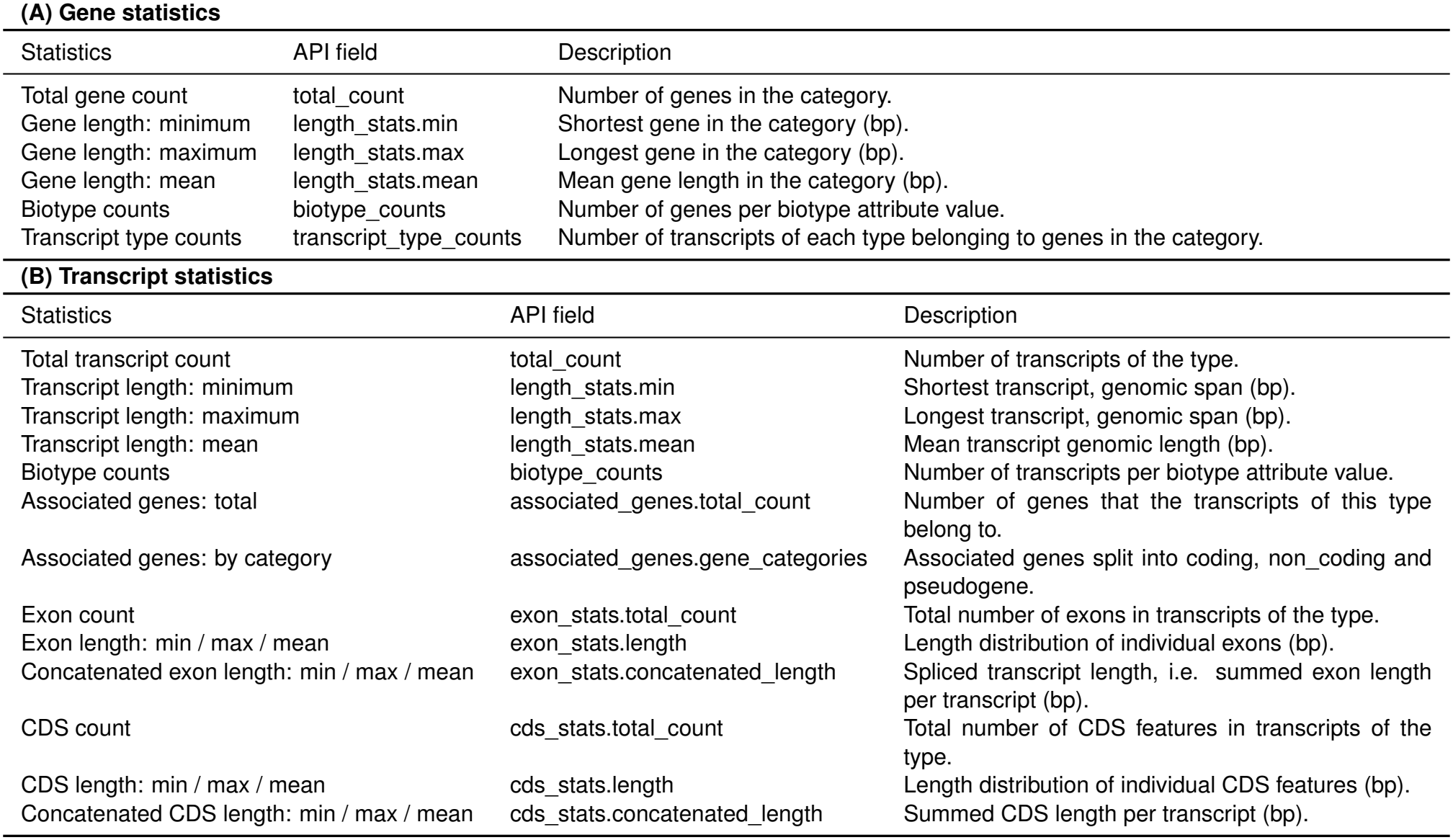
List of summary statistics of genes (A) and transcripts (B) available for each annotation, with their API field and description.

| **(A) Gene statistics** |  |  |
| Statistics | API field | Description |
|---|---|---|
| Total gene count | total_count | Number of genes in the category. |
| Gene length: minimum | length_stats.min | Shortest gene in the category (bp). |
| Gene length: maximum | length_stats.max | Longest gene in the category (bp). |
| Gene length: mean | length_stats.mean | Mean gene length in the category (bp). |
| Biotype counts | biotype_counts | Number of genes per biotype attribute value. |
| Transcript type counts | transcript_type_counts | Number of transcripts of each type belonging to genes in the category. |
| **(B) Transcript statistics** |  |  |
| Statistics | API field | Description |
| Total transcript count | total_count | Number of transcripts of the type. |
| Transcript length: minimum | length_stats.min | Shortest transcript, genomic span (bp). |
| Transcript length: maximum | length_stats.max | Longest transcript, genomic span (bp). |
| Transcript length: mean | length_stats.mean | Mean transcript genomic length (bp). |
| Biotype counts | biotype_counts | Number of transcripts per biotype attribute value. |
| Associated genes: total | associated_genes.total_count | Number of genes that the transcripts of this type belong to. |
| Associated genes: by category | associated_genes.gene_categories | Associated genes split into coding, non_coding and pseudogene. |
| Exon count | exon_stats.total_count | Total number of exons in transcripts of the type. |
| Exon length: min / max / mean | exon_stats.length | Length distribution of individual exons (bp). |
| Concatenated exon length: min / max / mean | exon_stats.concatenated_length | Spliced transcript length, i.e. summed exon length per transcript (bp). |
| CDS count | cds_stats.total_count | Total number of CDS features in transcripts of the type. |
| CDS length: min / max / mean | cds_stats.length | Length distribution of individual CDS features (bp). |
| Concatenated CDS length: min / max / mean | cds_stats.concatenated_length | Summed CDS length per transcript (bp). |

### Annotation completeness

Gene-set completeness is estimated with BUSCO v6.0.0 (Manni et al., 2021) using the eukaryotic gene set, and maintained in a separate open-source project, the BUSCO-tracker (github.com/guigolab/BUSCO-tracker), which runs a weekly pipeline (GitHub Actions) (Figure 7). For each incoming annotation, the pipeline retrieves its assembly and resolves their sequence identifiers, gffread v0.12.7 (Pertea and Pertea, 2020) extracts protein sequences and the longest isoform per gene is kept, and BUSCO is run in protein mode against the eukaryota_odb12 lineage (129 markers). Results are published as a tab-separated file that Annotrieve scans weekly, storing the percentages of complete, single-copy, duplicated, fragmented and missing markers per annotation. Because the input is the annotated protein set rather than the assembly, these values measure the completeness of the annotation, not of the underlying genome. Malformed annotations (e.g. missing “CDS” or “transcripts” or “CDS” pointing directly to “gene”), which account for 2% of the index, may fail when extracting annotations and some may have a low completeness score.

### Taxon-level aggregation

To support queries across taxonomic groups, summary statistics are pre-computed for every node of the NCBI taxonomic tree and stored as aggregates. After each import, we recompute, for each node, the number of annotations, assemblies, and organisms it contains. We also recompute the distributions (mean, median, standard deviation, minimum, maximum, and n) of the counts of coding genes, non-coding genes, and pseudogenes; of mRNA, lncRNA, tRNA, and miRNA transcripts; and of the five BUSCO metrics.

### System architecture

Annotrieve is hosted at the CRG, on a server with Ubuntu 24, 4 vCPUs and 6 GB of RAM; when idle, it uses less than 1 GB of RAM. Annotrieve is composed of six Docker images orchestrated with Docker Compose (Figure 7): (1) an NGINX container that serves the static Next.js web application, proxies the API requests to the backend, and serves the bgzip-compressed, CSI-indexed GFF3 files used by the JBrowse 2 genome browser and caches responses for 2 hours; (2) a FastAPI application (Python), served by Gunicorn with 4 workers, that exposes the API; (3) MongoDB 8, which stores metadata and pre-computed aggregates; (4) Redis, which acts as the message broker; (5) a Celery image with 2 workers that run the scheduled jobs in the background; and (6) a Celery beat scheduler that triggers them.

### Programmatic access

The CLI (annocli) and the web application (Next.js) consume the API exposed by FastAPI. The core endpoints are /*annotations*, /*assemblies*, /*organisms* and /*taxons* (GET and POST). They return a paginated list of the records contained in the Annotrieve database. The /*annotations* nested endpoints share a common set of parameters, so a query can be applied to list records, to export them, to count them by any field or to summarise their statistics. Filters include taxonomy identifiers (matched against the full lineage, so a single identifier selects an entire clade), assembly and BioProject accessions, source database, annotation provider, annotation pipeline, feature types, feature sources, biotypes, RefSeq category, assembly level, status and type, release-date bounds, and annotation identifiers. The annocli CLI provides four commands: *download, summary, stats* and *alias. Download* retrieves annotations, and optionally their assemblies, for one or more taxa; *summary* and *stats* export the content and the gene and transcript statistics of each annotation as tables; and *alias* reconciles sequence names between an annotation and its assembly. The API and CLI provide programmatic access for pipelines and software that require automation at scale, while the web application is more suitable for exploratory and didactic usage. Both are open-source and documented (genome.crg.cat/annotrieve/api-docs and github.com/guigolab/annocli).

## Discussion

Annotrieve fills a gap that existing annotation infrastructure leaves open. The major repositories such as Ensembl and NCBI do not have common metadata schemas, and single laboratories and large annotation efforts have been publishing annotations on Zenodo, figshare or FTP servers (Malovichko et al., 2026; Saenko et al., 2026b). With its unique approach, Annotrieve does not compete with existing resources as it does not generate or interpret annotations. Instead, Annotrieve provides a cross-provider unified metadata schema in which annotations can be found, described and compared before they are retrieved, ultimately making genome annotation more FAIR (Wilkinson et al., 2016) for the community.

To allow standardised comparison, Annotrieve computes statistics, such as coding and non-coding gene counts, with provider-independent rules. With this approach, summary statistics from different sources can be consistently compared, at the cost of occasionally disagreeing with a provider’s own summary. We consider this an acceptable trade-off for a comparison resource, and we invite users to investigate the additional feature summaries extracted at the transcript level and classified based on the source’s own definition.

Besides unifying access to NCBI and Ensembl, Annotrieve centralises large-scale annotations generated by third-party groups that do not own the corresponding genome assemblies. Although the ENA recently introduced a decoupled workflow, enabling GFF3 annotations to be submitted separately from assemblies, these external annotations historically had no path into primary archives. As a result, valuable datasets from biodiversity initiatives and methods developers have remained scattered outside indexed repositories. Demonstrating the platform’s immediate impact, Annotrieve’s first registry submission added 2,055 TOGA2 annotations, making a single laboratory the largest contributor of 2026 releases. For contributors, indexing annotation from where they host them is automated via GitHub (see Community Registry), and gives an immediate effect on discoverability without losing ownership of the underlying resource.

In addition, Annotrieve can be useful for non-specialist laboratories that want to compare their custom-produced annotations with those from the main annotation providers. This may be particularly useful when no annotation for the species exists, and the metrics of the produced annotation can be compared with the metrics characteristic of the species’ clade to assess whether they are within the range observed for that clade. However, as our Annotrieve-informed analysis shows, for most length-related metrics, two pipelines annotating the same assembly differed more than one pipeline annotating two species of the same class, whereas gene counts were more robust. This likely reflects the parametrisation of the annotation (exon, intron, intergenic lengths, splice site metrics, etc.) characteristic of each annotation strategy. With this caveat, Annotrieve could also be employed as a framework to integrate different annotations for the same assembly into a unique reference annotation. That is what users would prefer, rather than dealing with different inconsistent annotations.

Our Annotrieve-informed analysis has also revealed great disparities in non-coding gene annotations, compared with protein-coding genes. Rather than reflecting underlying biology, the large disparity in the number of annotated lncRNAs, tRNAs and rRNAs within the same clade is likely reflecting that existing annotation pipelines have poor and variable performance across species. This is particularly true for lncRNAs, whose annotation relies largely on RNA sequencing. Our analysis suggests that absence or low counts of non-coding genes should not be read as a biological signal and calls for improvement in the annotation of non-coding genes.

Several limitations should be stated. Coverage is constrained by what the tracker can automatically access, so annotations distributed without a stable URL, or only as supplementary material, remain invisible. BUSCO completeness is computed against the most general lineage and it does not measure precision, i.e. it is not capable of detecting over-annotated assemblies. This supports comparison across all eukaryotes but is less sensitive than a clade-specific lineage would be. Finally, the platform reflects the providers’ own errors as it records and exposes ingestion failures, but it does not correct them. The main priorities for the future are the integration of further annotation sources and the generation of training material. We believe that centralising access, processing annotation uniformly and leaving ownership with providers can be a sustainable model for managing the growing body of genome annotation in the era of biodiversity genomics.

## Data availability

Data indexed on Annotrieve are made publicly available by NCBI (www.ncbi.nlm.nih.gov/) and Ensembl (www.ensembl.org/), alongside community-contributed records. The Annotrieve web application is available at genome.crg.cat/annotrieve and its API at genome.crg.cat/annotrieve/api/v0/annotations, documented at genome.crg.cat/annotrieve/api-docs. The code for processing and automation is stored in different repositories: processing pipeline, database and front end at github.com/guigolab/annotrieve, annocli at github.com/guigolab/annocli, the annotation tracker at github.com/guigolab/genome-annotation-tracker, the BUSCO scores at github.com/guigolab/BUSCO-tracker, and the registry for submitting annotations at github.com/guigolab/annotrieve-registry. All the analyses in the manuscript were carried out using a data-freeze from the whole Annotrieve collection in December 2026. The data-freeze and the code for generating the plots can be found at doi.org/10.5281/zenodo.25251539 and github.com/guigolab/annotrieve-paper.

## Acknowledgements

We thank the ERGA and EBP Annotation Committee for their valuable feedback on the Annotrieve project. We thank the Hiller Lab at the Senckenberg Research Institute for the first Community Registry contribution and for feedback on the submission requirements. We thank the present and past members of the Guigó Lab, Iseult, Silvia, Tamara and Fabien for their feedback on the manuscript. We thank Rut Carbonell Garcia (CRG) for administrative support. We acknowledge the support of the Spanish Ministry of Science and Innovation through the Centro de Excelencia Severo Ochoa (CEX2020-001049-S, MCIN/AEI/10.13039/501100011033), and the Generalitat de Catalunya through the CERCA programme.

## Funding

This work has been funded by the European Union’s Horizon Europe under the grant agreement No 101072892 and by the Spanish Ministry of Science and Innovation (PID2021-128956NB-I00 and PID2024-160196NB-I00, both funded by MICIU/AEI/10.13039/501100011033/FEDER, UE).

## Competing interests

None declared.

## Supplementary Information

**Table S1.** Annotations used as examples in the main text. Annotation IDs are Annotrieve identifiers and can be used to retrieve each annotation through the API.

| Species | Assembly | Annotation |
|---|---|---|
| *Sus scrofa* | GCA_048338725.1 | b5eea700caafd5865845d2d6077b549a |
| *Sus scrofa* | GCA_048338725.1 | d6616ff34f48360426440ecd4c24d4b8 |
| *Sus scrofa* | GCA_048338725.1 | 3f3f5c0b81ffda9e08666026a940585d |
| *Drosophila histrio* | GCA_958299025.2 | eee5735719c50d6f1a97974f2e353fde |
| *Drosophila ananassae* | GCF_017639315.1 | e8733f5c85cf73d2570fcd2811661a8b |
| *Drosophila melanogaster* | GCA_000001215.4 | 75807e8a2d8a4d8edaa80e02d2374b9b |

**Table S2.**
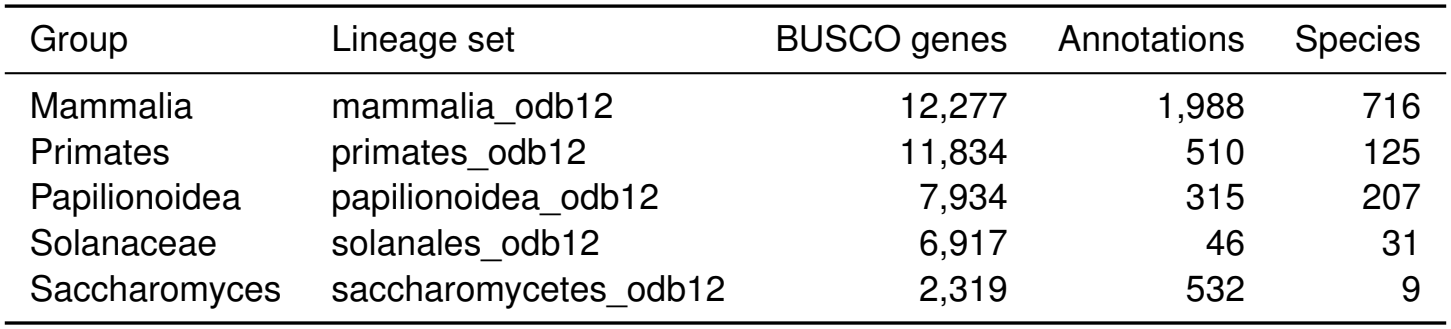
Lineage-specific BUSCO sets compared with eukaryota_odb12 (Figure 4B). For each taxonomic group, every annotation with a eukaryota_odb12 score was scored again against the closest odb12 lineage in protein mode on the longest protein per gene, as in the Annotrieve pipeline. BUSCO genes: number of markers in the lineage set (129 in eukaryota_odb12). Annotations and Species: annotations scored with both sets, and the species they belong to, counted as in Figure 4. Primate annotations were scored with both primates_odb12 and mammalia_odb12, so they are counted in both groups.

| Group | Lineage set | BUSCO genes | Annotations | Species |
|---|---|---|---|---|
| Mammalia | mammalia_odb12 | 12,277 | 1,988 | 716 |
| Primates | primates_odb12 | 11,834 | 510 | 125 |
| Papilionoidea | papilionoidea_odb12 | 7,934 | 315 | 207 |
| Solanaceae | solanales_odb12 | 6,917 | 46 | 31 |
| Saccharomyces | saccharomycetes_odb12 | 2,319 | 532 | 9 |

**Table S3.** BUSCO gene ids and descriptions of the 8 genes consistently missing in all *Saccharomyces* annotations when assessed using the eukaryota_odb12 gene set.

| BUSCO id | Description |
|---|---|
| 10261918at2759 | splicing factor |
| 1898821at2759 | BETA-CATENIN-LIKE PROTEIN 1 |
| 15082at2759 | Eukaryotic translation initiation factor 3 subunit |
| 163257at2759 | SERINE/ARGININE REPETITIVE MATRIX PROTEIN 1 |
| 190958at2759 | Pre-mRNA-splicing factor |
| 272987at2759 | Conserved oligomeric Golgi complex subunit 6 |
| 25498at2759 | eukaryotic translation initiation factor 3 subunit |
| 2083at2759 | peptidyl-prolyl cis-trans isomerase |

**Figure S1.**
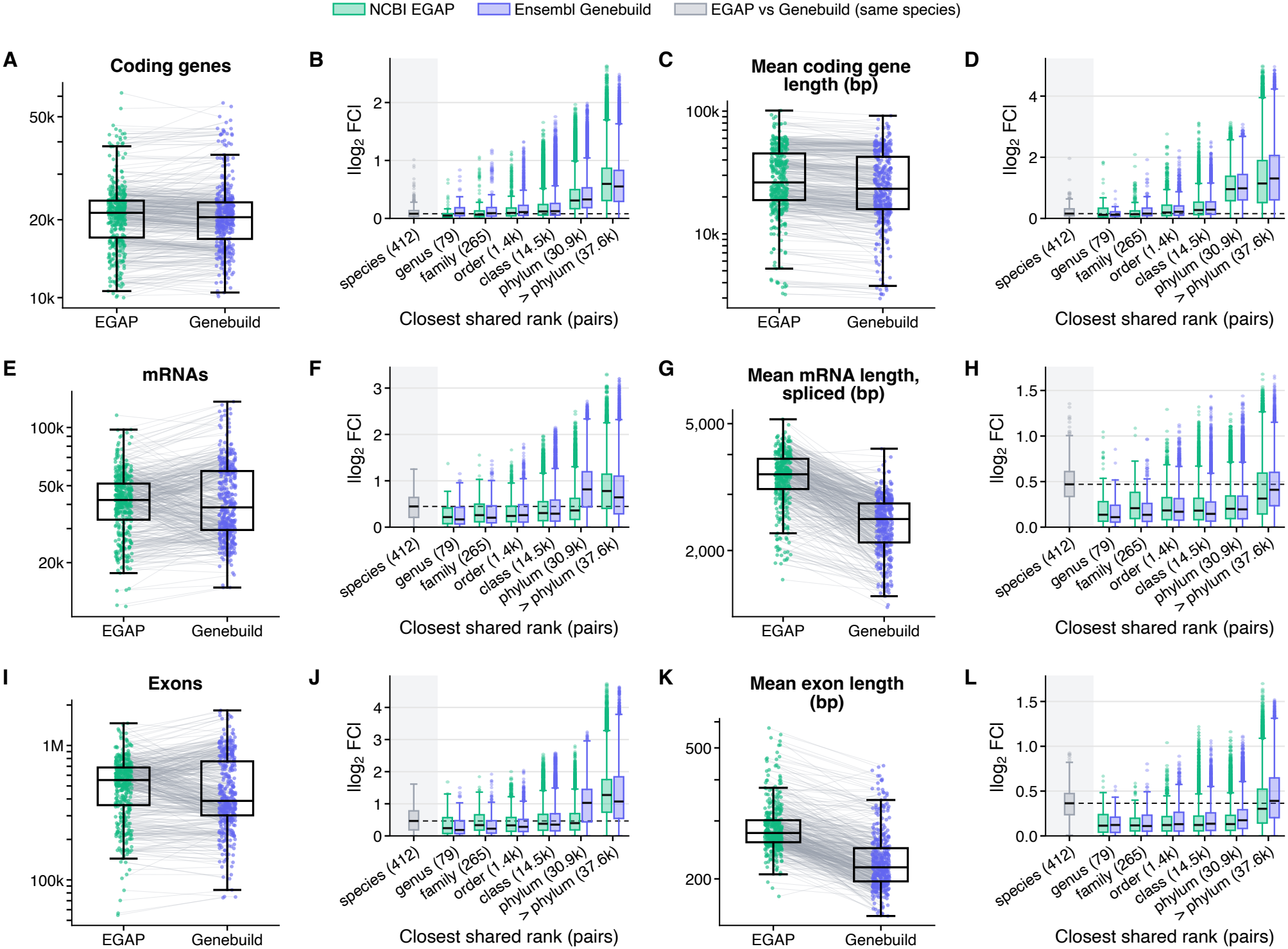
Differences between annotation pipelines compared with differences between species, for all six protein-coding gene metrics. Annotations and comparisons as in Figure 5. For each metric, the left panel gives its values in the two pipelines on a log scale (each point is one species, and a grey line joins its two annotations). The right panel gives the absolute log_2_ fold change between the two pipelines on the same assembly (species), and between pairs of species grouped by the closest taxonomic rank they share (number of pairs in parentheses): both annotated by NCBI EGAP (green) or both by Ensembl Genebuild (blue). **(A, B)** Coding gene count. **(C, D)** Mean coding gene length (genomic span). **(E, F)** mRNA count. **(G, H)** Mean spliced mRNA length. **(I, J)** Exon count, over all mRNAs. **(K, L)** Mean exon length. Boxes show the median and interquartile range, whiskers extend to 1.5 times the interquartile range, and points beyond the whiskers are drawn individually. Data as of December 2026.

**Figure S2.**
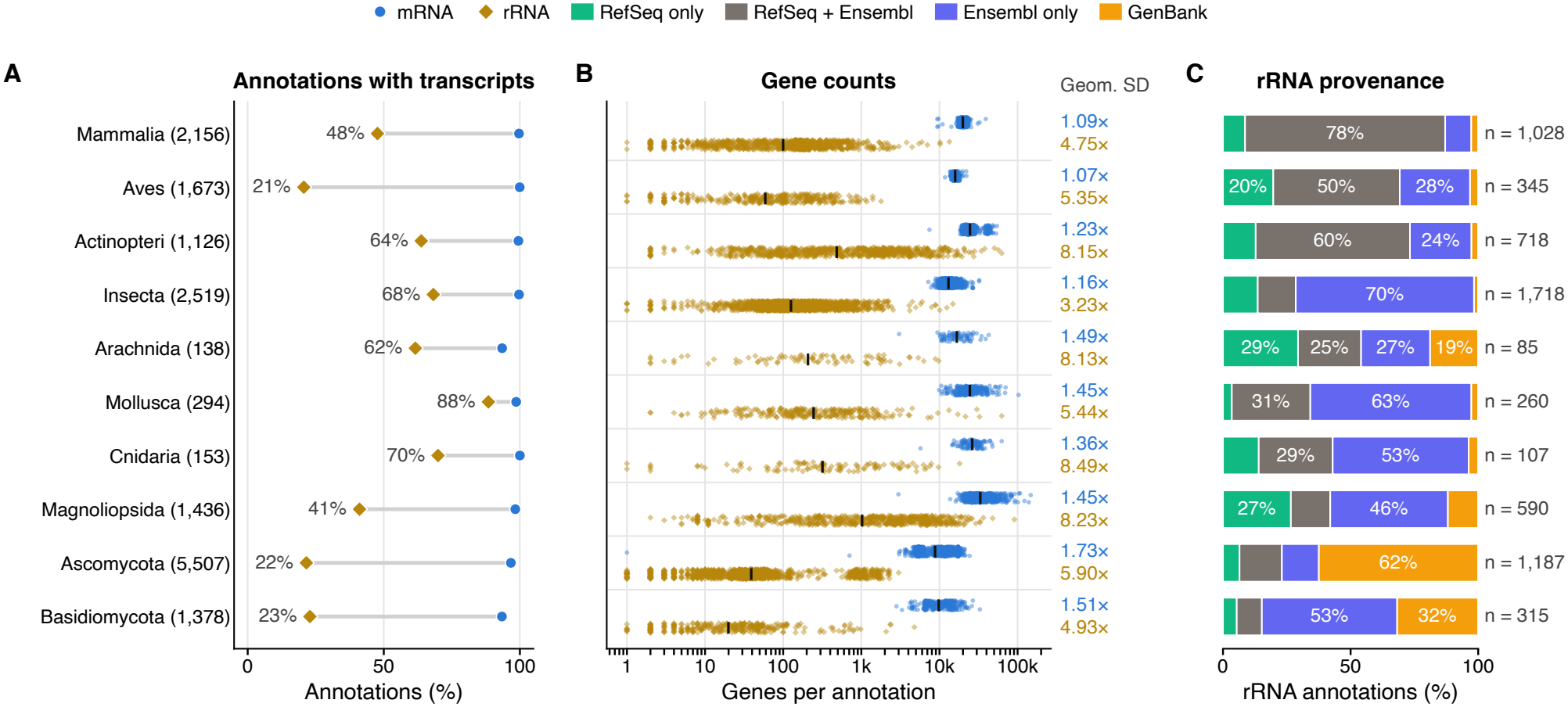
mRNA and rRNA annotation across ten eukaryotic lineages. Annotations, lineages and statistics as in Figure 6, with rRNA in place of lncRNA. An annotation is counted as having rRNAs if it contains at least one transcript of type rRNA; pseudogenic rRNAs are not included. **(A)** Percentage of annotations with mRNA (blue circles) and rRNA (gold diamonds) transcripts. The value next to each diamond gives the percentage with rRNAs. **(B)** Number of protein-coding genes with mRNAs (blue) and of non-coding genes with rRNAs (gold) in each annotation that has rRNA transcripts, on a log scale. Black ticks mark the geometric mean, and the values on the right give the geometric standard deviation across annotations. **(C)** Source of the annotations with rRNA transcripts (number of annotations on the right). Data as of December 2026.

**Figure S3.**
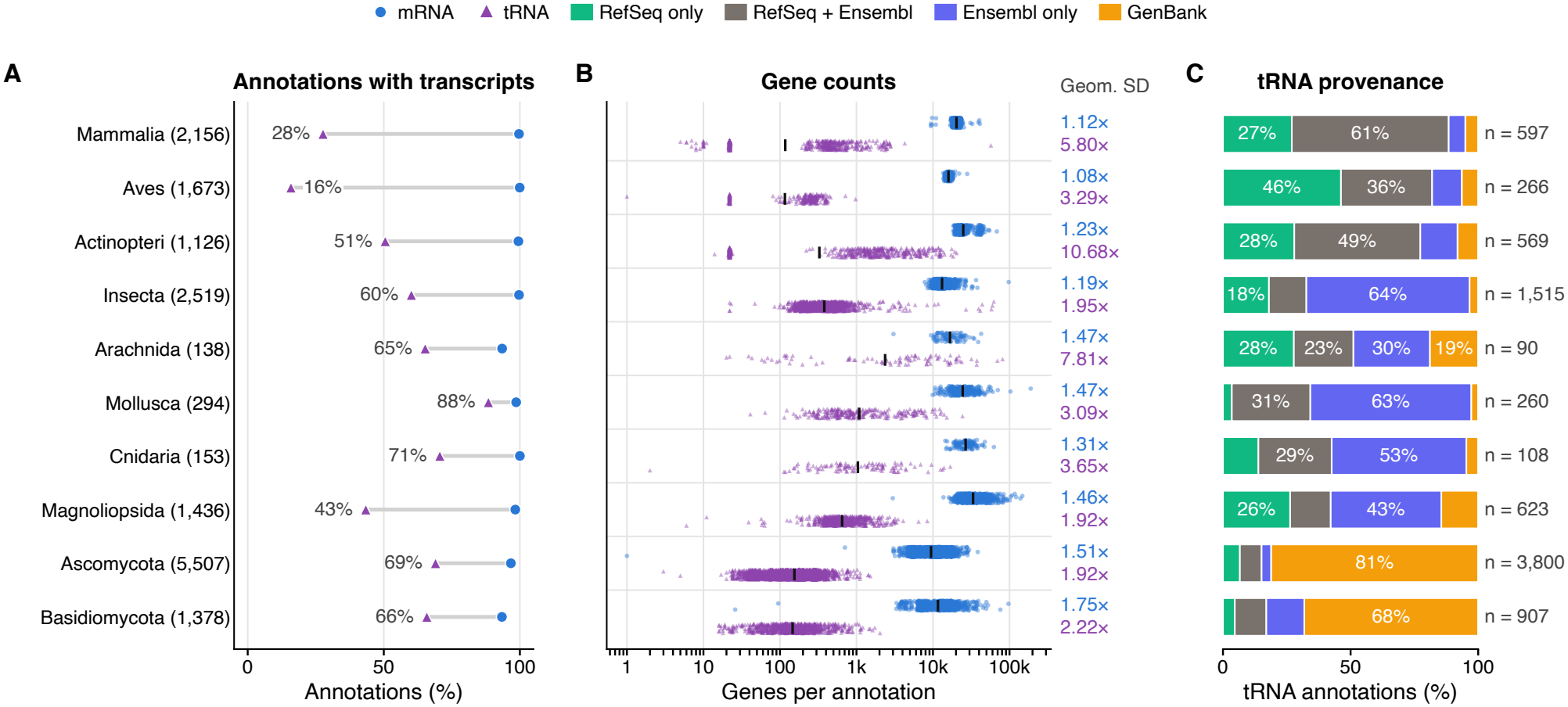
mRNA and tRNA annotation across ten eukaryotic lineages. Annotations, lineages and statistics as in Figure 6, with tRNA in place of lncRNA. An annotation is counted as having tRNAs if it contains at least one transcript of type tRNA; pseudogenic tRNAs are not included. **(A)** Percentage of annotations with mRNA (blue circles) and tRNA (purple triangles) transcripts. The value next to each triangle gives the percentage with tRNAs. **(B)** Number of protein-coding genes with mRNAs (blue) and of non-coding genes with tRNAs (purple) in each annotation that has tRNA transcripts, on a log scale. Black ticks mark the geometric mean, and the values on the right give the geometric standard deviation across annotations. The vertical group of points at 22 tRNA genes in mammals, birds and Actinopteri consists mostly of Ensembl annotations that contain only mitochondrial tRNAs. **(C)** Source of the annotations with tRNA transcripts (number of annotations on the right). Data as of December 2026.

## Notes

https://genome.crg.cat/annotrieve/

### Competing Interest Statement

The authors have declared no competing interest.

